# Defined Amino Acid Mixture and Fructooligosaccharides Attenuate Hyperglycemia, Weight Gain, and Adiposity in Diet-Induced Obese Mice

**DOI:** 10.64898/2026.12.25.776816

**Authors:** Uday Saxena, Shreya Shahapur, Sadiya Mehboob, Priyanka Jadhav, Tanisha Samal, Markendeya Gorantla

**Affiliations:** Utopia Therapeutics Pvt Ltd, CDFD Technology Incubator, Uppal, Hyderabad, India

**Keywords:** UT-18, fructooligosaccharides, combination, diet-induced obesity model, fasting glucose, adiposity

## Abstract

**Background:** Prebiotic fructooligosaccharides (FOS) and a defined oral amino acid formulation (UT-18) may influence glucose regulation and body composition. This study evaluated metabolic outcomes for UT-18 alone and UT-18 + FOS in a diet-induced obesity model.

**Methods:** Male C57BL/6 mice in disease-control, UT-18 monotherapy, and UT-18 + FOS groups (n=7/group) were evaluated over 84 days of high-fat feeding. Body weight, fasting glucose, and terminal tissue weights were assessed.

**Results:** Mean body-weight change was 25.43 ± 18.45% in controls, 2.09 ± 10.27% with UT-18, and 4.19 ± 5.30% with UT-18 + FOS. Integrated fasting-glucose exposure was 17256.00 ± 818.89, 13242.00 ± 1372.35, and 12939.00 ± 449.36 mg/dL·day, respectively. Recorded terminal fat normalized to body weight was 7.43 ± 3.55% in controls, 1.90 ± 0.96% with UT-18, and 1.59 ± 1.06% with the combination.

**Conclusions:** Both UT-18 alone and UT-18 + FOS produced consistent metabolic effects characterized by lower weight gain, lower cumulative fasting glycemia, and markedly lower terminal recorded fat. If confirmed clinically, these oral formulations could have utility as adjuncts to diet and standard care in people with dysglycemia and excess adiposity. Human efficacy, dose, tolerability, and long-term safety remain to be established.

## 1. Introduction

Diet-induced obesity is accompanied by progressive adiposity, impaired glucose homeostasis, ectopic lipid deposition, and chronic low-grade inflammation. Nutritional interventions capable of influencing several components of this phenotype may be useful as preventive or adjunctive approaches, particularly when they do not depend exclusively on appetite suppression.

FOS are nondigestible prebiotic carbohydrates that can influence microbial fermentation, short-chain fatty acid production, and metabolic signaling. Experimental and clinical literature links prebiotic interventions with changes in glucose homeostasis, appetite regulation, and adiposity, although results vary by population, dose, and intervention [2,5,6,13–16].

Prior evidence provides a quantitative context for the glycemic findings. In a systematic review of 29 animal trials and meta-analysis of 12 publications, Le Bourgot et al. reported approximately 18% lower fasting glycemia overall with FOS, and approximately 22% lower fasting glycemia in high-fat-fed rodents [2]. Human randomized studies have also reported effects of oligofructose on body weight, appetite-related hormones, and glucose regulation [5,6]. These studies differ in endpoints, dose, and population and do not provide direct efficacy comparisons with UT-18.

UT-18 is a defined mixture of amino acids developed as an oral metabolic formulation and evaluated here alone and in combination with FOS. Published studies establish that dietary amino-acid availability and composition can influence metabolic homeostasis. Ruocco et al. (2020) showed that manipulation of dietary amino acids can prevent and reverse obesity-associated phenotypes in mice through changes in energy-homeostatic pathways [17]. Fontana et al. (2016) reported improved metabolic outcomes following reduced dietary branched-chain amino-acid consumption [18]. Cummings et al. (2018) demonstrated restoration of metabolic health following decreased consumption of branched-chain amino acids in experimental models [19]. Solon-Biet et al. (2014) found that dietary macronutrient balance, rather than calorie intake alone, influenced cardiometabolic health in mice [20]. Together, these studies support the broader relevance of amino-acid nutrition to weight regulation and glucose metabolism. They investigated dietary manipulations distinct from UT-18 and therefore provide biological context rather than direct evidence of UT-18 efficacy or mechanism.

The combination study examined whether co-administration altered the metabolic response or tolerability profile relative to UT-18 alone.

A further rationale arises from the intestinal actions of UT-18. Earlier work described UT-018-associated stem-cell chemoattractant activity and intestinal healing in a DSS colitis model [8], with related findings for the combination formulation in intestinal disease [9]. The intestine communicates with the liver through portal delivery of microbial metabolites, nutrients, and inflammatory mediators. Accordingly, improvements in intestinal homeostasis may influence hepatic glucose production, lipid handling, and systemic metabolic balance. This gut–liver axis provides a complementary framework alongside amino-acid metabolic signaling for examining UT-18 effects on glycemia, body-weight gain, and adiposity.

## 2. Materials and methods

### 2.1 Ethics and study setting

The study was conducted at Cology Biosciences Pvt Ltd, University of Hyderabad, India, under IAEC approval UHIAEC-25-040 (approved 21 April 2025) and CPCSEA registration 151/1999/CPCSEA/22.7.1999.

### 2.2 Animals and housing

Thirty-five male C57BL/6 mice, 6–7 weeks old at randomization, were housed individually under a 12-hour light/dark cycle, controlled temperature and humidity, with purified water and a 60% high-fat pelleted diet available ad libitum. Following at least seven days of acclimatization, mice were assigned to respective groups (n=7/group).

### 2.3 Interventions

The orally administered groups were disease control (PBS vehicle), UT-18 and UT-18 + FOS, each given once daily at 10 mL/kg for 84 days. A 10% (w/v) FOS solution was prepared in sterile 1× PBS. UT-18, 1.25 mL stock was mixed with 5 mL PBS to obtain a stated 25 mM preparation. The combination used the stated UT-18 concentration in FOS solution.

### 2.4 Outcomes

Body weights were recorded throughout the study. Fasting blood glucose was measured after a 12-hour fast on days 0, 14, 28, 42, 56, 70, and 84. At necropsy, liver, kidneys, spleen, lung, heart, brain, testes, and a “recorded fat” compartment were weighed.

### 2.5 Statistical analysis

Data are presented as mean ± SD, with individual points displayed where practical. Glucose area under the curve (AUC) was calculated by the trapezoidal method across days 0–84. Pairwise comparisons used two-sided Welch’s t tests; p<0.05 was the significance threshold. P-values were not adjusted for multiple comparisons.

## 3. Results

### 3.1 Clinical observations

No deaths or morbidity were reported in the study. Gross postmortem examination noted isolated fibrous urinary-bladder nodules across several groups.

### 3.2 Body-weight trajectory

Disease-control mice gained 6.14 ± 5.08 g (25.43 ± 18.45% from baseline), compared with 0.43 ± 2.57 g (2.09 ± 10.27%) with UT-18 and 1.00 ± 1.29 g (4.19 ± 5.30%) with the combination. Comparisons versus control (UT-18 p=0.016; combination p=0.022); interpretation is constrained by higher and more variable baseline weights in controls. The combination did not differ significantly from UT-18 alone (p=0.643).

**Figure 1.**
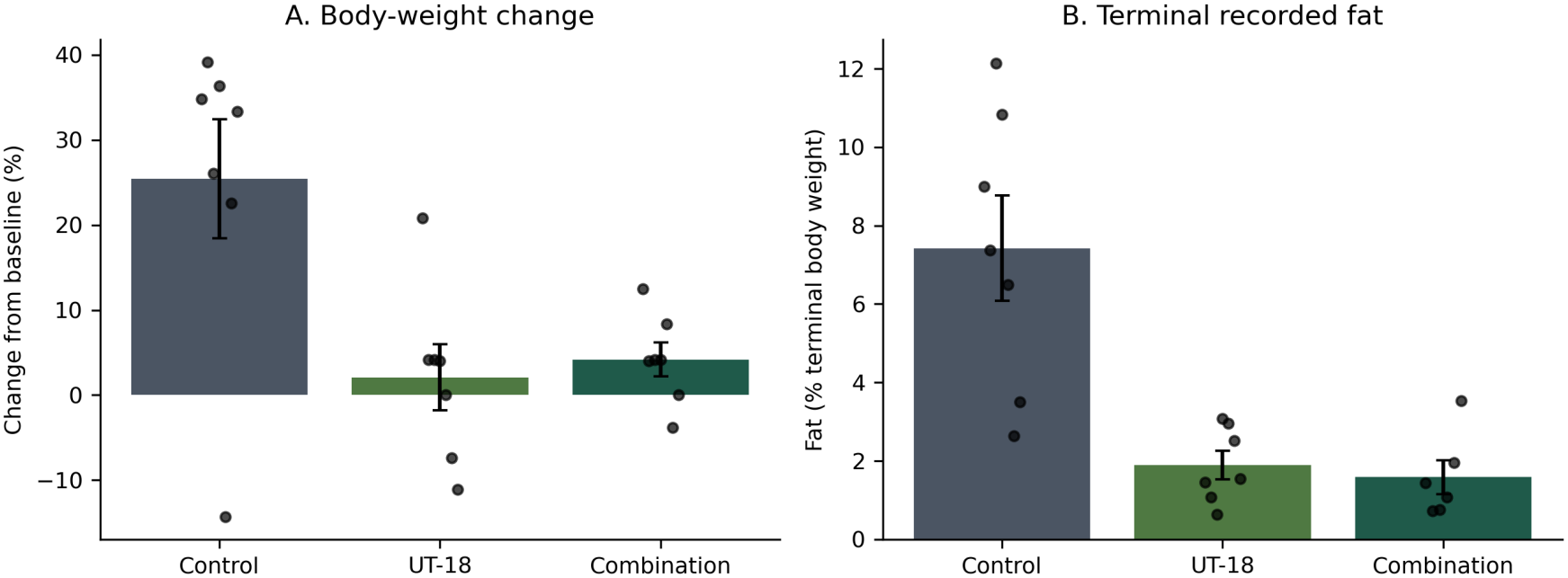
Body-weight change and terminal recorded fat. Bars show mean ± SEM; points represent individual animals.

### 3.3 Serial fasting glucose

High-fat-fed controls developed sustained fasting hyperglycemia. Mean glucose AUC was 17256.00 ± 818.89 mg/dL·day in controls, 13242.00 ± 1372.35 with UT-18, and 12939.00 ± 449.36 with UT-18 + FOS. Both active groups reduced integrated glycemic exposure versus control (UT-18 p<0.001; combination p<0.001). The combination AUC was not significantly different from UT-18 alone (p=0.595).

**Figure 2.**
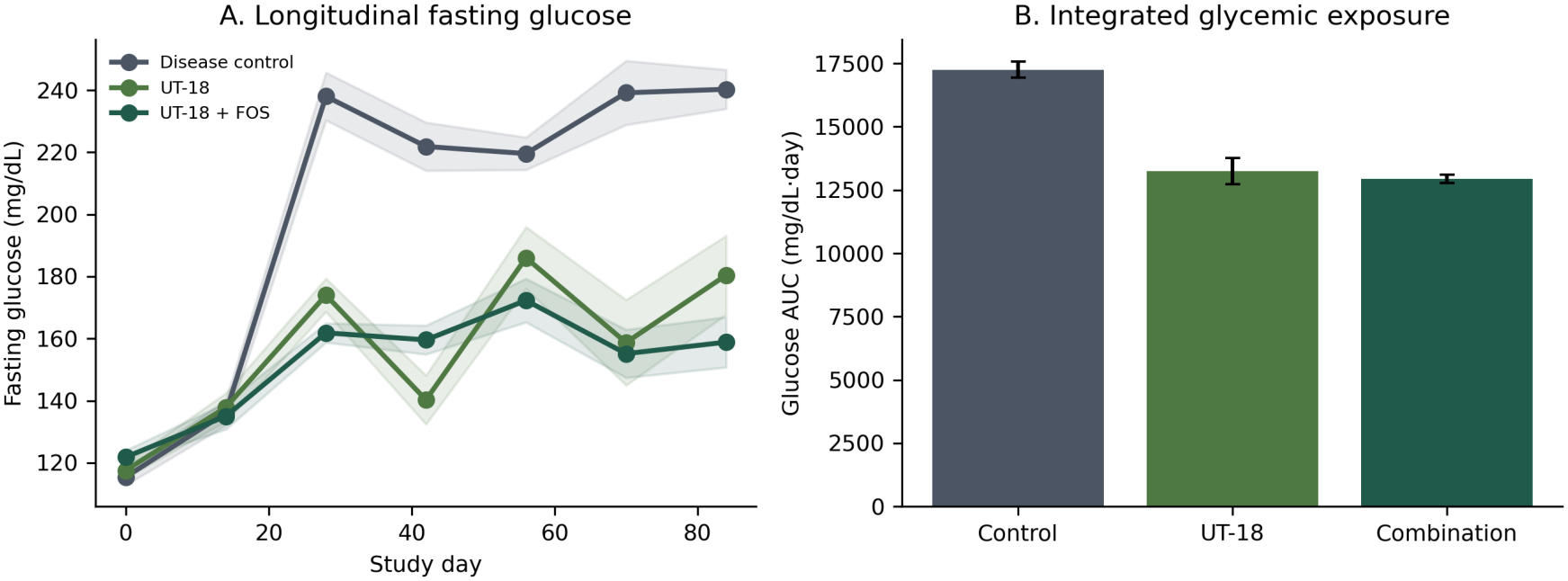
Fasting glucose during 84 days of high-fat feeding. A, mean ± SEM at each sampling point. B, trapezoidal AUC from days 0–84. No multiplicity correction was applied.

### 3.4 Terminal fat and organ weights

Terminal recorded fat was 2.32 ± 0.94 g in controls, 0.49 ± 0.25 g with UT-18, and 0.41 ± 0.28 g with UT-18 + FOS (combination n=6). When normalized to terminal body weight, values were 7.43 ± 3.55%, 1.90 ± 0.96%, and 1.59 ± 1.06%, respectively. Both active groups differed from control (UT-18 p=0.006; combination p=0.004), whereas the combination did not differ significantly from UT-18 alone (p=0.595). Other organ weights are summarized in Table 2.

**Table 1.**
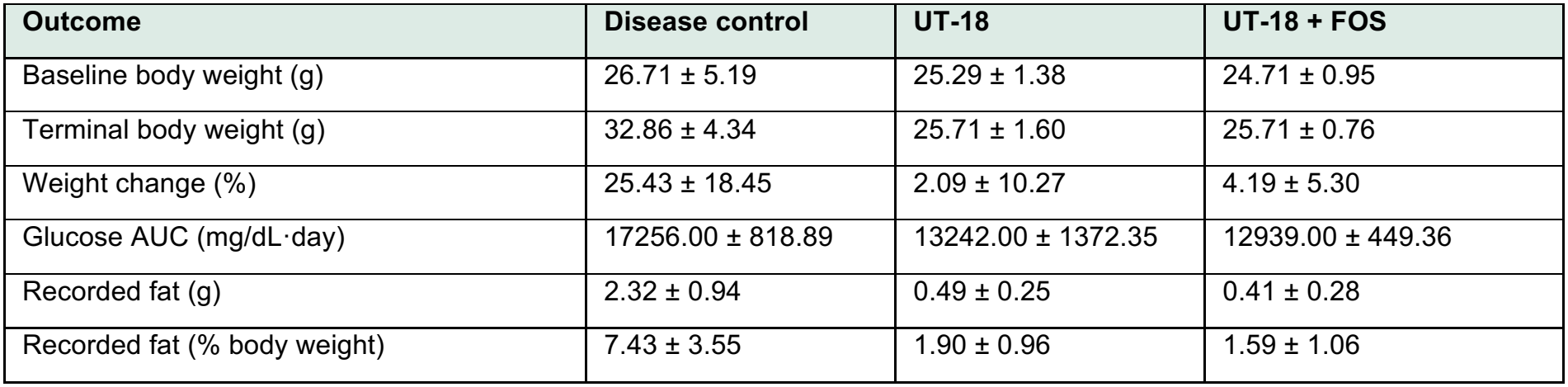
Integrated metabolic outcomes for UT-18, the combination, and common control.

| **Outcome** | **Disease control** | **UT-18** | **UT-18 + FOS** |
|---|---|---|---|
| Baseline body weight (g) | 26.71 ± 5.19 | 25.29 ± 1.38 | 24.71 ± 0.95 |
| Terminal body weight (g) | 32.86 ± 4.34 | 25.71 ± 1.60 | 25.71 ± 0.76 |
| Weight change (%) | 25.43 ± 18.45 | 2.09 ± 10.27 | 4.19 ± 5.30 |
| Glucose AUC (mg/dL·day) | 17256.00 ± 818.89 | 13242.00 ± 1372.35 | 12939.00 ± 449.36 |
| Recorded fat (g) | 2.32 ± 0.94 | 0.49 ± 0.25 | 0.41 ± 0.28 |
| Recorded fat (% body weight) | 7.43 ± 3.55 | 1.90 ± 0.96 | 1.59 ± 1.06 |

**Table 2.** Terminal absolute organ weights (g), mean ± SD.

| **Organ** | **Disease control** | **UT-18** | **UT-18 + FOS** |
|---|---|---|---|
| Liver | 1.54 ± 0.36 | 1.30 ± 0.26 | 1.65 ± 0.21 |
| Kidneys | 0.45 ± 0.22 | 0.40 ± 0.11 | 0.34 ± 0.06 |
| Spleen | 0.15 ± 0.13 | 0.07 ± 0.03 | 0.14 ± 0.10 |
| Lung | 0.28 ± 0.05 | 0.28 ± 0.05 | 0.29 ± 0.05 |
| Heart | 0.21 ± 0.08 | 0.16 ± 0.02 | 0.18 ± 0.04 |
| Brain | 0.41 ± 0.09 | 0.39 ± 0.04 | 0.35 ± 0.05 |
| Testes | 0.25 ± 0.06 | 0.23 ± 0.04 | 0.22 ± 0.05 |

**Figure 3.**
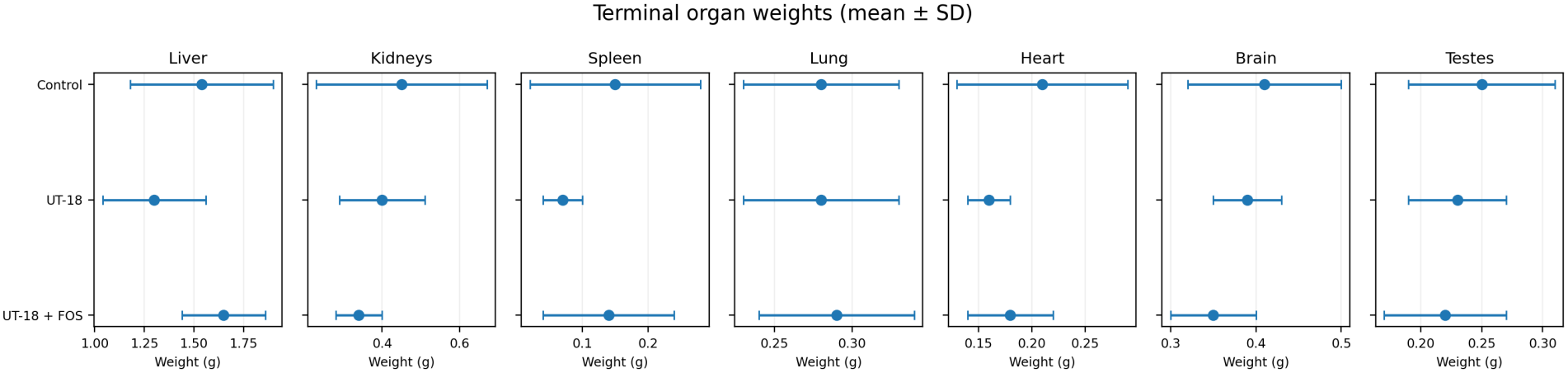
Terminal organ weights in disease-control, UT-18, and UT-18 + FOS groups. Points show group means; whiskers indicate SD. These measurements describe organ weights and do not independently establish organ toxicity or safety.

## 4. Discussion

The principal finding is a convergent metabolic signal across three endpoint classes. During high-fat feeding, both UT-18 alone and UT-18 + FOS were associated with lower body-weight gain, lower cumulative fasting glycemia, and lower recorded terminal fat than the disease-control group. The effects were not confined to a single measurement or sampling day, which strengthens the biological coherence of the observation despite the design.

The magnitude of glycemic improvement is notable in relation to published prebiotic interventions. Le Bourgot et al. [2], in a systematic review of 29 animal trials and meta-analysis of 12 publications, reported reductions in fasting glucose of 18% overall and 22% in high-fat-fed rodents receiving FOS. In the present study, fasting-glucose AUC over 84 days was 23.3% lower with UT-18 alone and 25.0% lower with UT-18 + FOS than with vehicle. These responses are numerically of a similar order to the published FOS effects, although cumulative glycemic exposure and fasting-glucose concentrations are distinct endpoints. Human oligofructose studies provide additional translational context [5,6,13].

The adiposity response also merits comparison with amino-acid supplementation studies. In diet-induced obese rats, Jobgen et al. [21] reported that 12 weeks of dietary L-arginine supplementation reduced relative white-fat-pad weights by 30%, despite matched energy intake; white-fat-pad gain was 35% with arginine versus 98% in controls. In the present mouse study, terminal measured fat mass was 78.9% and 82.3% lower with UT-18 and UT-18 + FOS, respectively, and body-weight-normalized fat was 74.4% and 78.6% lower. Absolute body-weight gain was attenuated by 93.0% and 83.7%, respectively. These are substantial responses, but the rat study examined established obesity and defined white-fat depots, whereas the current study examined attenuation of weight gain during high-fat feeding and the harvested fat compartment is not anatomically resolved. Therefore, the numerical differences cannot establish superiority over arginine alone. Studies of dietary amino-acid manipulation [17–20] further support the biological plausibility of coordinated changes in glycemia and adiposity, although amino-acid restriction and supplementation are mechanistically distinct interventions.

The metabolic response to UT-18 can be considered in the context of two connected biological processes. First, amino-acid availability and composition influence nutrient sensing, energy balance, and glucose metabolism [17–20]. Second, the intestinal effects reported for UT-018—including stem-cell chemoattractant activity and improved intestinal healing in experimental colitis [8]—suggest a potential route by which local tissue homeostasis may affect systemic metabolism. The gut–liver axis is central to this relationship: intestinally derived nutrients and microbial metabolites reach the liver through the portal circulation, while gut-associated inflammatory signaling can influence hepatic insulin responsiveness, glucose production, and lipid metabolism. Improved intestinal homeostasis could therefore contribute to the reductions in glycemic exposure and adiposity observed here, alongside direct metabolic effects of the formulation. These mechanisms provide a biologically grounded interpretation of the DIO findings; the present study quantified weight, glucose, and fat endpoints rather than directly measuring intestinal regeneration, portal metabolites, or hepatic signaling.

### 4.1 Potential human utility and translational path

UT-18 alone and the combination may be relevant to human metabolic health because the three principal signals observed here—fasting glycemia, weight gain, and adiposity—are clinically important components of obesity-associated metabolic dysfunction. These oral formulations could ultimately be investigated as nutritional or therapeutic adjuncts to lifestyle intervention and established medical care, particularly in adolescents and adults with overweight or obesity accompanied by impaired fasting glucose, prediabetes, or increased visceral adiposity. They should not be presented as replacements for proven obesity or diabetes treatments based on these data.

## Declarations

### Ethics approval

UHIAEC-25-040; CPCSEA registration 151/1999/CPCSEA/22.7.1999.

## Acknowledgments

The authors acknowledge the study personnel at Cology Biosciences Pvt Ltd.

## Notes

### Competing Interest Statement

The authors have declared no competing interest.

